# Striatal cholinergic interneurons hyperpolarize dopaminergic axons through tonic activation of nicotinic receptors

**DOI:** 10.64898/2026.12.22.776124

**Authors:** Vinayak Ghosh, Paul F. Kramer

## Abstract

Striatal cholinergic interneurons shape dopamine release by acting on nicotinic and muscarinic receptors present on dopaminergic axons. While phasic stimulation of cholinergic transmission is predominantly excitatory and drives dopamine transmission in vivo and in vitro through nicotinic receptors, it is less understood how tonic cholinergic interneuron firing, a predominant firing state, alters signaling in and release from dopaminergic axons. Here we show that tonic activation of nicotinic receptors on dopaminergic axons hyperpolarizes the axonal resting membrane potential and decreases unstimulated dopamine release. This hyperpolarization cannot be explained by the depolarizing current that nAChRs carry at rest. We propose instead that it arises from the ions passing through nicotinic receptors into the thin dopaminergic axon, and we find that Na^+^/K^+^-ATPase and SK channel activity each contribute to the hyperpolarized axonal potential. Small shifts in axonal resting membrane potential of the magnitude produced by tonic nicotinic signaling are sufficient to reshape propagating action potentials and to speed the arrival of action potential-evoked Ca^2+^ transients at distant terminals. Tonic cholinergic firing therefore provides a tunable signal that sets unstimulated dopamine release and shapes the timing of action potential arrival at terminal axonal release sites.

## INTRODUCTION

Midbrain dopaminergic neurons regulate movement, motivation, and reward learning through the release of dopamine (DA) from extensively branched axons in the dorsal striatum and nucleus accumbens (NAc)(1-4). DA release is driven by both action potentials (APs) originating in midbrain cell bodies and controlled locally within the striatum(5). In particular, striatal cholinergic interneurons (CINs) activate nicotinic acetylcholine receptors (nAChRs) expressed on dopaminergic axons to modulate or directly evoke DA release(6-9). Most of what is known about this interaction comes from phasic cholinergic signaling resulting from brief, synchronized CIN activity and its time-locked effect on evoked DA release.

Phasic CIN activation is predominantly excitatory and can initiate Aps within distal dopaminergic axons independently of somatic firing, providing local control over DA output (7, 10) that, in the NAc, contributes to effort-related behavior in vivo(11). In some cases, phasic CIN stimulation can also produce frequency-dependent inhibition of DA release (9, 12), even when CIN activation evokes no measurable DA release on its own(12). This apparent inhibition may not reflect a separate inhibitory mechanism. Instead, nAChR-mediated excitation itself produces a period of reduced axonal excitability, analogous to depolarization block in the soma(13).

In the absence of phasic activation, CINs and dopaminergic neurons are both still spontaneously active(14, 15), leading to sustained acetylcholine (ACh) and DA transmission. In vivo, ACh and DA fluctuate together with a small temporal offset, due to the influence of extrastriatal glutamatergic inputs(16, 17). Of note, when nAChRs are inhibited in the dorsal striatum, baseline DA transmission increases without a corresponding change in phasic release, suggesting that tonic CIN activity may regulate tonic DA release(12). However, it remains unclear how tonic nAChR activation, which produces phasic, synaptic-like depolarizations(10), could regulate DA axons over a longer timescale to modulate tonic DA release.

To address this gap, we used electrophysiological recordings from dopaminergic axons, combined with functional imaging of DA release and Ca2+ signaling, to understand how tonic CIN–nAChR signaling alters axonal physiology. We found that tonic CIN–nAChR signaling maintains a hyperpolarized resting membrane potential (RMP) in dopaminergic axons across major striatal regions and suppresses AP-independent DA release. Unexpectedly, inhibiting nAChRs depolarized these axons, opposite to the direction predicted by the depolarizing current these receptors carry at rest. Direct axonal recordings revealed that the hyperpolarized RMP depends substantially on electrogenic Na+/K+-ATPase activity(18, 19), and, to a lesser extent, on small-conductance Ca^2+^-activated K+ (SK) channels(20). Depolarizing dopaminergic axons by an amount comparable to that produced by nAChR inhibition altered the waveform of propagating APs and the timing of AP-evoked signals within terminal axons. Together, these findings identify tonic CIN–nAChR signaling as a physiological mechanism that maintains the basal electrophysiological state of striatal dopaminergic axons and establish a mechanistic link between presynaptic cholinergic tone, dopamine-axon RMP, and AP signaling through the terminal axonal arbor.

## RESULTS

### Tonic CIN–nAChR signaling onto DA axons maintains a hyperpolarized RMP

CINs are tonically active neurons that consistently fire APs at a rate between 2 and 10 Hz (14, 21) depending on striatal subregion(22). The extent to which tonic CIN activity directly regulates unstimulated or evoked DA release from dopaminergic axons remains unclear. Inhibition of nAChRs in the dorsal striatum increases the amplitude of unstimulated DA release in vivo without affecting the peak DA release evoked by optogenetic stimulation of the cell bodies(12). This could reflect increased unstimulated DA release, or increased DA evoked by single APs propagating from the soma. Moreover, DA release is shaped by multiple local circuit mechanisms that could, in turn, be shaped by nAChR-dependent signaling(23-27). Thus, we first examined DA release by activating dopaminergic axons under conditions that isolate CIN activation of nAChRs on dopaminergic axons with an isolation ACSF that inhibits dopamine D2, GABA-B, and muscarinic receptors (see methods). To monitor DA release, we expressed the genetically encoded DA sensor dLight1.2 (28) in the dorsomedial striatum (DMS) and evoked DA release by electrical stimulation of dopaminergic axons outside the striatum (Fig. 1A–C). We used this published method (9) to examine how tonic nAChR activity influences phasic DA release without phasic CIN stimulation.

**Figure 1.**
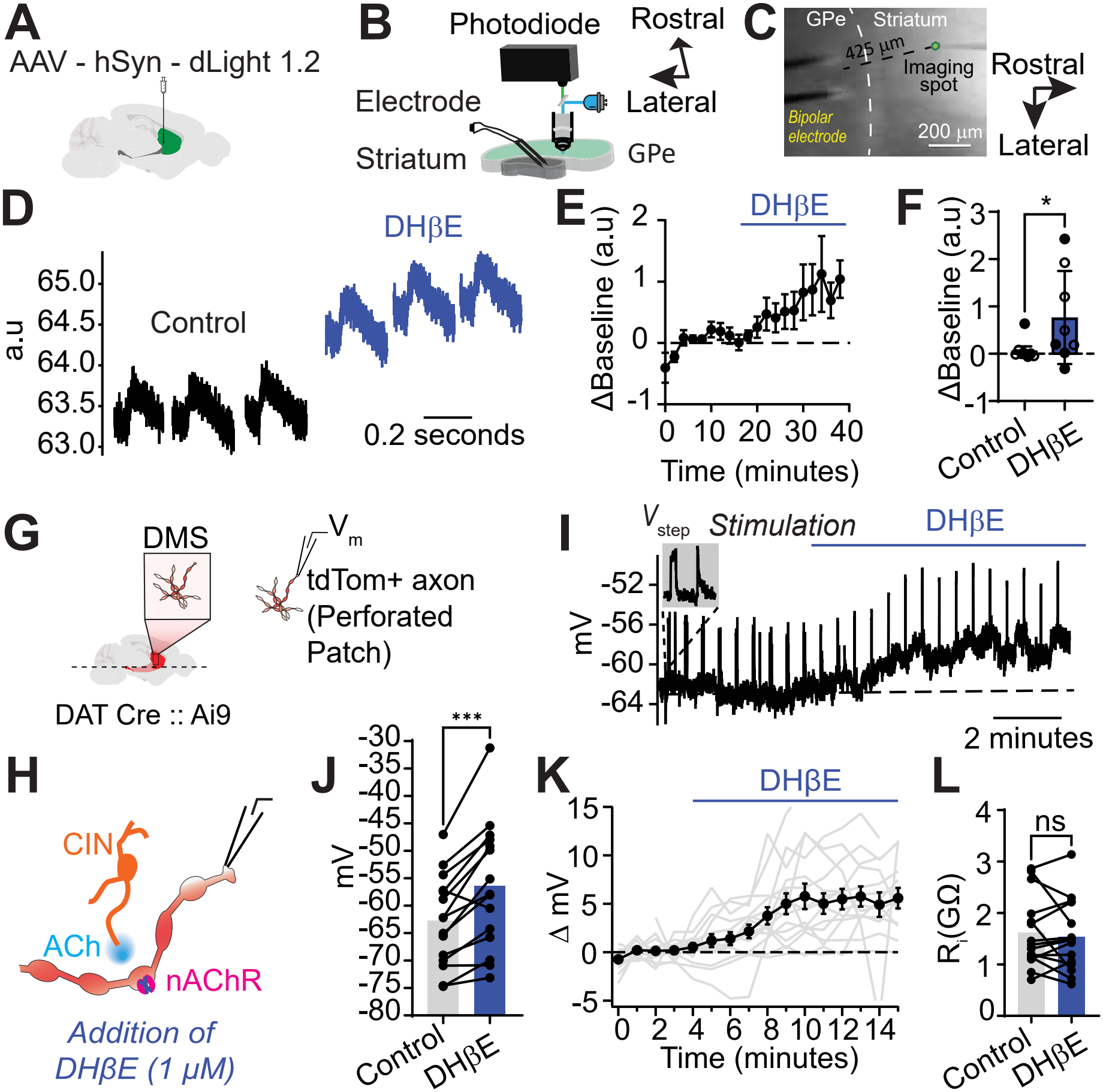
Tonic CIN-nAChR signaling onto DA axons maintains a hyperpolarized RMP. (A) dLight1.2 injected into the DMS of wildtype mice. (B) Schematic showing the experimental setup: Stimulation of propagating APs from the GPe while recording using LED excitation and a photodiode in the DMS. (C) Fluorescence image of horizontal DMS sections showing the imaging spot(green circle) for the representative traces. (D) Example photodiode traces showing the change in baseline (a.u.) of evoked dLight1.2 response to evoked AP by single electrical stimulation of a bipolar electrode while washing in DHβE (1μM). (E) Average time course ±SEM trace showing the baseline (subtracted from control) upon washing in DHβE (1μM). (F) Change in baseline in DHβE (1μM) compared to control (a.u). n = 8 recordings from 5 mice, Average ΔBaseline (a.u), Control = 0.0737 ± 0.8163, DHβE = 0.7664 ± 0.3476, Mann-Whitney, two-tailed p-value = 0.0463. Experiments shown in unshaded circles used a setup in which Chrimson-R was injected into the SNc and dLight into the DMS. Experiments shown in shaded circles were from the setup shown in A-C. Baseline events from both types of experiments were added together. (G) Schematic showing perforated patch recordings of tdTomato + DA axons from the dorsomedial striatum (DMS) in DAT-Cre::Ai9 mice. (H) Schematic showing the experimental setup - recording from tdTomato + DA axons in iso.ACSF and then washing in DHβE (1μM) to block nAChRs expressed on DA axons. (I) Example trace showing the RMP of a DA axon in iso.ACSF followed by DHβE (1μM) wash-in. Inset shows test pulse (500 ms, 5pA) followed by electrical stimulation. (J) RMP in DHβE (1μM) wash-in compared to control. n = 15 axons from 10 mice; Average RMP (mV), Control = −62.76 ± 2.129, DHβE = −56.42 ± 2.969, paired parametric t-test, two-tailed p-value = 0.0002). (K) Average time course of baseline subtracted change in RMP on DHβE (1μM) wash-in. (L) Input resistance of membrane in DHβE (1μM) wash-in compared to control. n = 15 axons from 10 mice; Average Ri (GΩ), Control = 1.616 ± 0.179, DHβE = 1.537 ± 0.178, paired parametric test, two-tailed p-value = 0.5089.

With this method, we found that the inhibition of α4β2-containing nAChRs by DHβE (1 µM) (29) did not significantly alter the peak amplitude of AP-mediated DA release (Supplementary Fig. 1A–B; n = 6 recordings from 3 mice, Average peak DA (ΔF/F0), Control = 0.9514 ± 0.03207, DHβE = 1.008 ± 0.06830, paired parametric t-test, two-tailed p-value = 0.5184), consistent with previous results for propagating APs stimulated outside the striatum(12). However, electrical stimulation is non-selective and activates all cells near the stimulator, including CINs, which contribute substantially to intrastriatally evoked DA release through nAChRs(9, 30). To specifically stimulate dopaminergic axons while measuring DA release, we next expressed the red-shifted optogenetic protein Chrimson-R (31) in dopaminergic neurons, in combination with the green channel dLight1.3b in the DMS (Supplementary Fig. 1C)(28). As with our electrical stimulation result, DHβE (1 µM) did not alter the peak amplitude of optogenetically evoked DA release (Supplementary Fig. 1D, n = 6 recordings from 3 mice, Average peak DA (ΔF/F0), Control = 1.037 ± 0.04559, DHβE = 1.007 ± 0.1278, paired parametric t-test, two-tailed p-value = 0.7938).

Evoked DA release from axons, either by propagating somatic activity or cholinergic excitation, depends on AP-mediated vesicle fusion at synaptic active zones(7, 32), and is abolished by knockout of the presynaptic protein RIM(33). However, DA release can also occur from spontaneous vesicle fusion independent of AP activity(34, 35), which could also underlie the unstimulated DA tone seen in the striatum of RIM KOs. This unstimulated DA release may underlie the increase in basal DA in the dorsal striatum when nAChRs are blocked in vivo(12). To test if unstimulated DA release is sensitive to nAChR modulation, we quantified whether the baseline dLight fluorescence was altered in the DMS following DHβE application. Pooling the electrical and optogenetic datasets revealed that nAChR inhibition significantly increased the unstimulated DA level (Fig. 1D-F; n = 8 recordings from 5 mice, Average ΔBaseline (a.u), Control = 0.0737 ± 0.8163, DHβE = 0.7664 ± 0.3476, Mann-Whitney, two-tailed p-value = 0.0463), suggesting that tonic nAChR activity directly modulates unstimulated DA release.

To understand how tonic nAChR signaling could alter unstimulated DA release without affecting evoked release, we next turned to electrophysiological recordings of axonal voltage. This method allows for single-axon measurements of how tonic nAChR activation directly affects axonal voltage and signaling in ways that might be lost in less sensitive bulk DA imaging(10, 23). We identified dopaminergic axons by Cre-dependent expression of tdTomato in DA transporter (DAT) expressing neurons (Fig. 1G). To measure the subthreshold voltage dynamics, we performed perforated patch-clamp recordings of DA axons in the DMS in isolation ACSF followed by application of DHβE (1 µM) (10, 23, 36) (Fig. 1H). Surprisingly, we found that inhibiting nAChR signaling led to a depolarization of the RMP of dopaminergic axons by an average of 6.349 ± 1.286 mV, an effect that reached steady state about 4 minutes post DHβE superfusion (Fig. 1I–K; n = 15 axons from 10 mice; Average RMP (mV), Control = −62.76 ± 2.129, DHβE = −56.42 ± 2.969, paired parametric t-test, two-tailed p-value = 0.0002). This change in RMP was not accompanied by a measurable change in the axonal input resistance (Ri) in the presence of DHβE (Fig. 1L; n = 15 axons from 10 mice; Average Ri (GΩ), Control = 1.616 ± 0.179, DHβE = 1.537 ± 0.178, paired parametric test, two-tailed p-value = 0.5089). Together, these findings demonstrate that tonic CIN activity maintains a hyperpolarized RMP in dopaminergic axons through nAChRs, while suppressing unstimulated DA release.

### nAChR-mediated hyperpolarization is due to tonic cholinergic signaling

We interpret the results above to indicate that DHβE depolarizes dopaminergic axons through the inhibition of tonic cholinergic activation of nAChRs. However, an alternate explanation is that DHβE directly depolarizes dopaminergic axons through off-target effects, or through weak partial agonism of nAChRs that puts the receptor into a non-conducting conformational state, as can happen for AMPA receptors(37). To test the specificity of the depolarization for DHβE, we took advantage of the fact that striatal dopaminergic axons express multiple populations of β2-containing nAChRs, including α4β2- and α6β2-containing receptors(38), with α6-containing nAChRs contributing prominently to CIN-mediated axonal excitation (10) (Fig. 2A). We therefore recorded the RMP of dopaminergic axons in the dorsal striatum during sequential application of conotoxin-PIA (Ctx-PIA), an antagonist of α6-containing nAChRs(39), followed by DHβE (Fig. 2A–B). Ctx-PIA partially depolarized the axonal RMP by 3.965 ± 1.615 mV, and subsequent application of DHβE produced an additional depolarization of 2.14 ± 3.38 mV (Fig. 2C–E; n = 7 axons from 5 mice, Average RMP (mV), Control = −67.95 ± 2.549, Ctx = −63.98 ± 2.307, DHβE = −61.84 ± 2.466, one-way ANOVA, post hoc Tukey correction, p-value Control vs Ctx = 0.180, Control vs DHβE = 0.0176, Ctx vs DHβE = 0.1112). The partial response to Ctx-PIA is consistent with α6β2-containing receptors comprising a subset of the β2-containing nAChRs expressed on dopaminergic axons(10). Thus, inhibition of distinct β2-containing nAChR populations depolarizes dopaminergic axons, indicating that the response is not specific to DHβE and that multiple nAChR populations contribute to maintaining the hyperpolarized axonal RMP.

**Figure 2.**
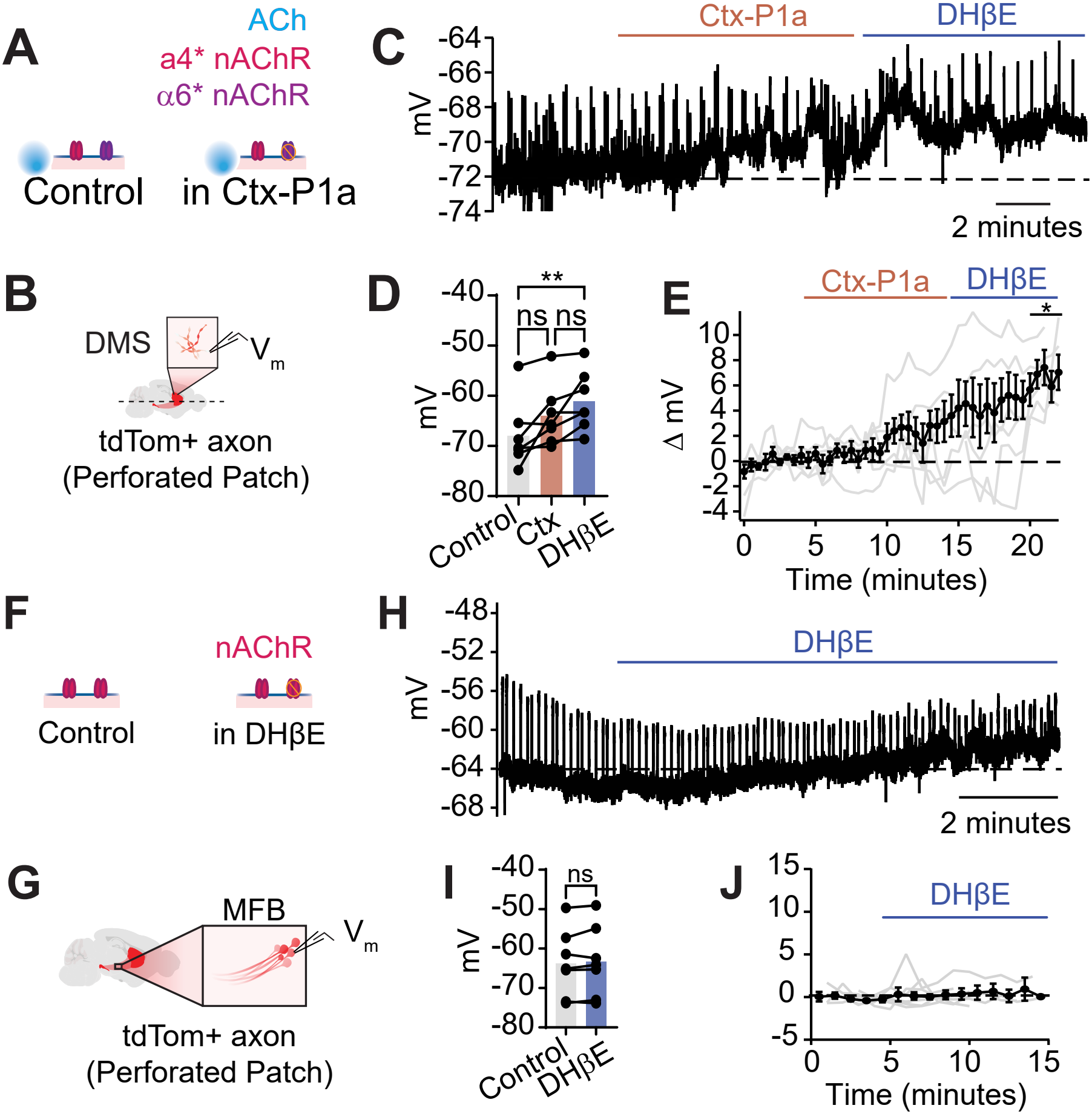
nAChR mediated hyperpolarization is due to tonic cholinergic signaling. (A) Schematic showing the presence of α6* nAChRs on striatal DA axons that can be blocked specifically by Conotoxin - PIA ( Ctx-PIA) while α4* nAChRs are blocked by DHβE. (B) Schematic showing perforated patch clamp of tdTomato + DA axons from the dorsomedial striatum (DMS) in DAT-Cre::Ai9 mice. (C) Example trace showing the RMP of a DA axon in iso.ACSF followed by Ctx-P1α (300 nM) wash-in followed by DHβE (1μM) wash-in. (D) RMP in Ctx-P1α (300 nM), DHβE (1μM) and control. n = 7 axons from 5 mice, Average RMP (mV), Control = −67.95 ± 2.549, Ctx = −63.98 ± 2.307, DHβE = −61.84 ± 2.466, one-way ANOVA, post hoc Tukey correction, p-value Control vs Ctx = 0.180, Control vs DHβE = 0.0176, Ctx vs DHβE = 0.1112) (E) Average time course of baseline subtracted change in RMP in iso.ACSF followed by Ctx-P1α (300 nM) wash-in showing partial depolarization effect followed by DHβE (1μM) wash-in. (F) Schematic showing the presence of α4* nAChRs on MFB DA axons that can be blocked by DHβE but do not have any CIN innervation. (G) Schematic showing perforated patch clamp of tdTomato + DA axons from the medial forebrain bundle (MFB) in DAT-Cre::Ai9 mice. (H) Example trace showing the RMP of a DA axon in iso.ACSF followed by DHβE (1μM) wash-in. (I) RMP in DHβE (1μM) compared to control. n = 7 axons from 7 mice, Average RMP (mV), Control = −63.75 ± 3.256, DHβE = −63.25 ± 3.401, paired t-test, two-tailed p-value = 0.2800 (J) Average time course of baseline subtracted change in RMP in iso.ACSF followed by DHβE (1μM) wash-in.

To further test these alternate hypotheses, we next asked whether DHβE-induced depolarization required endogenous cholinergic input. If DHβE caused a depolarization in the absence of endogenous cholinergic activity, this would support a direct mechanism of DHβE-mediated axonal depolarization. We therefore next obtained perforated-patch recordings from dopaminergic axons in the medial forebrain bundle (MFB), a region lacking spontaneous nAChR transmission (10, 23) (Fig. 2F–G). In contrast to dopaminergic axons in the DMS, DHβE produced no significant change in the RMP of MFB axons where spontaneous cholinergic input is lacking (Fig. 2H–J; n = 7 axons from 7 mice, Average RMP (mV), Control = −63.75 ± 3.256, DHβE = −63.25 ± 3.401, paired t-test, two-tailed p-value = 0.2800). Together, these findings support the hypothesis that tonic CIN signalling through β2-containing nAChRs, both with and without α6 subunits, maintains the hyperpolarized RMP of terminal dopaminergic axons in the DMS.

### Tonic CIN–nAChR-dependent hyperpolarization extends to the dopaminergic axons of the nucleus accumbens

Phasic CIN activity evokes DA release through nAChR activation in both the DMS and the NAc(6, 8). However, these regions differ in the magnitude, nAChR subunit composition, and ACh regulation(40-43). We therefore asked whether the tonic CIN-dependent hyperpolarization observed in the DMS is conserved in the NAc. Perforated-patch voltage recordings from tdTomato-positive DA axons in the NAc revealed that inhibition of nAChRs by DHβE (1 µM) depolarized the RMP by 6.350 ± 2.386 mV (Fig. 3A–E; n= 7 axons from 5 mice, Average RMP (mV), Control = −55.36 ± 2.361, DhβE = −49.01 ± 3.636, paired parametric t-test, two-tailed p-value = 0.0374). The magnitude and time course of depolarization were comparable to those observed in the DMS. Together, these findings demonstrate that tonic CIN activity through nAChRs maintains a hyperpolarized RMP in dopaminergic axons across functionally distinct regions of the striatum, including both the DMS and NAc.

### Na+/K+-ATPase and SK-channel activity contribute to the hyperpolarized RMP of dopaminergic axons

In small-diameter neuronal compartments such as axons and thin dendrites, ionic current across the plasma membrane can produce large shifts in intracellular ion concentration. For example, a single AP can increase the intracellular Na+ ion concentration by as much as 10%(44). Dopaminergic axons are thin, with most striatal terminals ranging between 150 and 390 nm(45), making them susceptible to such shifts. Any change in intracellular Na+ needs to be extruded, which ultimately occurs through the Na+/K+-ATPase and, in turn, affects axonal excitability(46). Dopaminergic neurons highly express the Na+/K+-ATPase(19, 47). In our preparation, the axons we record from lack spontaneously generated APs apart from infrequent events evoked by nAChR signaling(10). We reasoned that nAChRs could nonetheless provide a standing source of Na+, since these ligand-gated channels are spontaneously activated by tonic CIN spiking in striatal sections, and pass both Na+ and Ca^2^+ at resting membrane voltages(10, 48, 49). We therefore next examined whether sufficient Na+ and Ca^2^+ were present at rest in dopaminergic axons to activate the Na+/ K+-ATPase (Fig. 4A). We observed an nAChR-dependent depolarization of the RMP in quiescent axons. We therefore asked whether electrogenic Na+/K+-ATPase activity contributes to the hyperpolarized axonal RMP under these conditions. Using perforated-patch recordings (Fig. 4B), we measured the RMP of dopaminergic axons during application of ouabain (1 μM), an inhibitor of the Na+/K+-ATPase(18, 50). Ouabain depolarized the axonal RMP by 18.77 ± 3.546 mV (Fig. 4C–E; n = 7 axons from 7 mice, Average RMP (mV), Control = −47.91 ± 2.192, Ouabain = −29.14 ± 3.3537, paired parametric t-test, two-tailed p-value = 0.0018). These findings indicate that electrogenic Na+/K+-ATPase activity contributes substantially to maintaining the hyperpolarized RMP of dopaminergic axons, even in the absence of AP firing.

**Figure 3.**
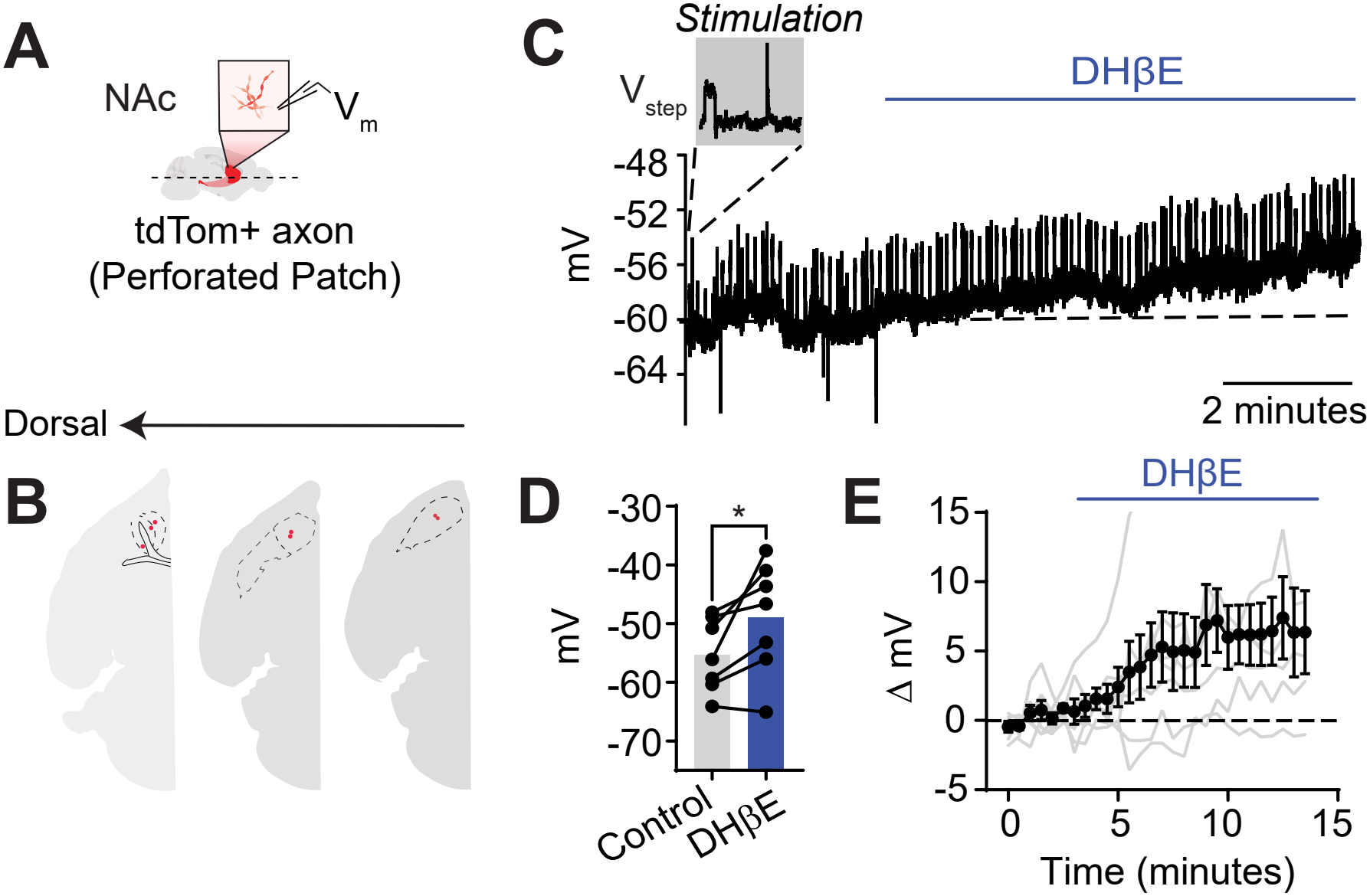
Tonic CIN–nAChR-dependent hyperpolarization extends to the dopaminergic axons of the nucleus accumbens. (A) Schematic showing perforated patch of tdTomato + DA axons from the nucleus accumbens (NAc) in DAT-Cre::Ai9 mice. (B) Schematic showing areas in the NAc where perforated patch recordings were performed from (red circle). (C) Example trace showing the RMP of a DA axon in iso.ACSF followed by DHβE (1μM) wash-in. Inset shows test pulse (500 ms, 5pA) followed by electrical stimulation. (D) RMP in DHβE (1μM) wash-in compared to control. n= 7 axons from 5 mice, Average RMP (mV), Control = −55.36 ± 2.361, DHβE = −49.01 ± 3.636, paired parametric t-test, two-tailed p-value = 0.0374. (E) Average time course of baseline subtracted change in RMP on DHβE (1μM) wash-in.

**Figure 4.**
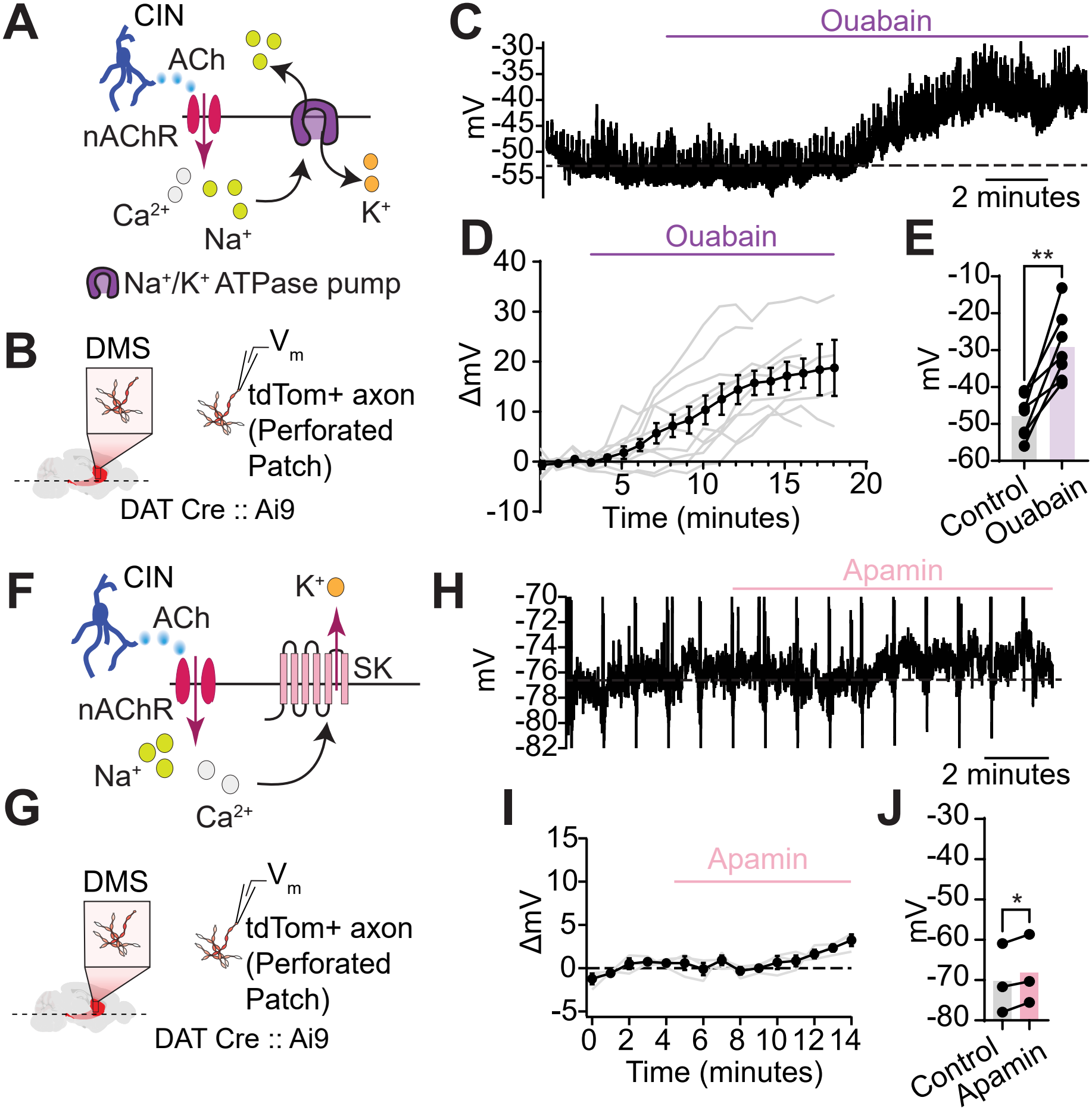
Na+/K+-ATPase and SK-channel activity contribute to the hyperpolarized RMP of dopaminergic axons. (A) Cartoon showing the proposed effect - CINs are tonically active neurons driving constant ACh release onto nAChRs on DA axons which allow the influx of Na+ and Ca2+ ions. This would cause an increase in the electrogenic activity of Na+/K+ ATPase pumps driving an overall outward current and keeping the membrane hyperpolarized. (B) Schematic showing perforated patch clamp of tdTomato + DA axons from the dorsomedial striatum (DMS) in DAT-Cre::Ai9 mice. (C) Example trace showing the RMP of a DA axon in iso.ACSF followed by Ouabain (1μM) wash-in. Ouabain blocks Na+/K+ ATPase pumps. (D) Average time course of baseline subtracted change in RMP on ouabain (1μM) wash-in. (E) RMP in Ouabain (1μM) wash-in compared to control. ; n = 7 axons from 7 mice, Average RMP (mV), Control = −47.91 ± 2.192, Ouabain = −29.14 ± 3.3537, paired parametric t-test, two-tailed p-value = 0.0018. (F) Cartoon showing the proposed effect - CINs are tonically active neurons driving constant ACh release onto nAChRs on DA axons which allow the influx of Na+ and Ca2+ ions. This would cause an increase in the internal Ca2+ concentration and mediate hyperpolarization through Ca2+ dependent SK channels. (G) Example trace showing the RMP of a DA axon in iso.ACSF followed by Apamin (300nM) wash-in. Apamin blocks Ca2+ dependent SK channels. (H) Average time course of baseline subtracted change in RMP Apamin (1μM) wash-in. (I) RMP in Apamin(1μM) wash-in compared to control. n = 3 axons from 2 mice (J) Average RMP (mV), Control = −70.18 ± 4.972, Apamin = −68.17 ± 4.999, paired parametric t-test, two-tailed p-value = 0.0277.

In addition to the Na+/K+-ATPase, dopaminergic neurons highly express SK channels that can modulate DA release (51) . Because nAChRs also pass Ca^2^+ in addition to Na+(49), we next tested the contribution of SK channels to the axonal RMP (Fig. 4F). We performed perforated-patch recordings (Fig. 4G) during bath application of apamin (300 nM), a selective SK-channel antagonist(52). Apamin produced a delayed depolarization of 2.016 ± 0.5930 mV in the axonal RMP (Fig. 4H–J; n = 3 axons from 2 mice, Average RMP (mV), Control = −70.18 ± 4.972, Apamin = −68.17 ± 4.999, paired parametric t-test, two-tailed p-value = 0.0277). This response was smaller in magnitude and developed more slowly than the depolarization produced by nAChR inhibition (Fig. 1I–K), indicating that SK channels make a smaller and temporally distinct contribution to the axonal RMP.

Together, these findings indicate that electrogenic Na+/K+-ATPase and SK channels contribute to maintaining a hyperpolarized RMP in dopaminergic axons.

### CIN–nAChR signaling shapes propagating action potentials in dopaminergic axons

Subthreshold modulation of the axonal RMP can alter AP waveforms sufficiently to alter neurotransmitter release dynamics at glutamate synapses in the cortex and hippocampus(36, 53, 54). Previous studies have shown that large shifts in axonal membrane potential reduce AP amplitude and increase AP duration in dopaminergic axons(23, 55), but it remains unclear whether small changes on the scale of a few mV could produce the same outcome. We therefore next investigated whether inhibition-induced changes in axonal RMP are sufficient to alter the waveform of propagating APs. We made whole-cell recordings from the main trunk of dopaminergic axons in the MFB and measured the properties of spontaneously generated APs propagating from the soma (Fig. 5A–B, left). Like terminal dopaminergic axons, MFB axons are high-input-resistance compartments that rest at relatively hyperpolarized membrane potentials(23).

**Figure 5.**
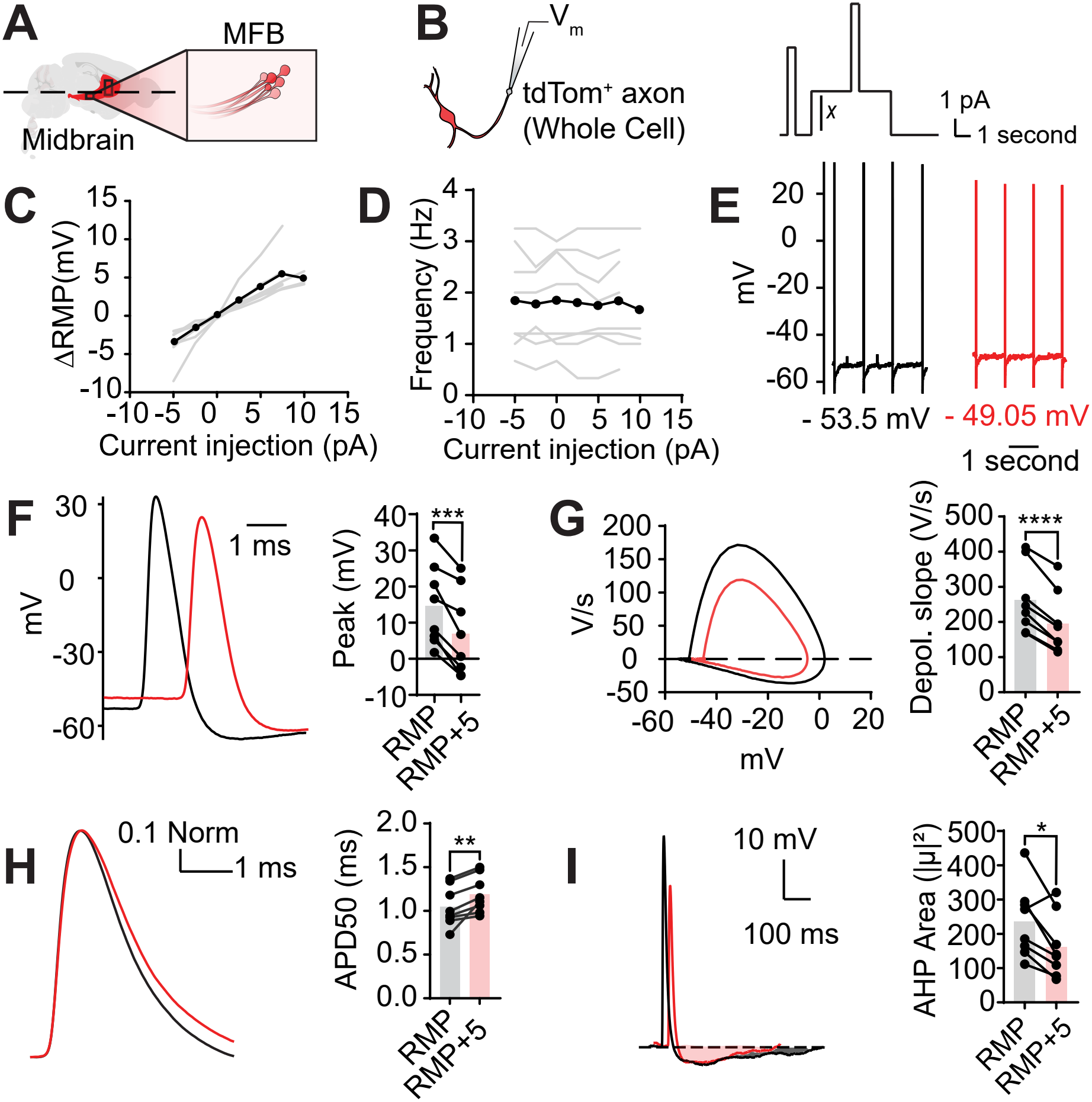
Depolarization mimicking the loss of tonic CIN–nAChR signaling reshapes propagating action potentials in dopaminergic axons. (A) Schematic showing the medial forebrain bundle (MFB) having axons connected to the cell body. (B) (Left) Whole cell patch clamping of MFB axons connected to the cell body. (Right) The clamping protocol : 500ms of 5pA test pulse followed by current injection of -7.5pA to +10pA to cause a 5mV depolarization for 5 seconds. During that time, a test pulse of 5pA for 500ms is also provided. (C) Changes in the RMP with increasing current injections. 8 axons from 5 mice. (D) Changes in the frequency of the APs upon increasing current injections. (E) Example trace showing APs in spontaneous condition at RMP (black) and APs on injecting current to cause a RMP+5mV (red) depolarization. (F) (Left) Example trace showing change in peak height. (Right) Peak height in depolarized condition (red) compared to spontaneous condition (black). n = 7 axons from 5 mice, Average peak (mV), RMP = 14.65 ± 3.949, RMP + 5 = 6.945 ± 4.169, paired parametric t-test, two-tailed p-value = 0.0004. (G) (Left) Example trace showing change in depolarization slope. (Right) Depolarization slope in depolarized condition (red) compared to spontaneous condition (black). n = 7 axons from 5 mice, Average depolarization slope (V/s), RMP = 261.5 ± 33.85, RMP + 5 = 193.9 ± 30.92, paired parametric t-test, two-tailed p-value < 0.0001 (H) (Left) Example trace showing change in APD50 (action potential duration at 50% depolarization). (Right) APD50 in depolarized condition (red) compared to spontaneous condition (black). n = 7 axons from 5 mice, APD50 (ms), RMP = 1.047 ± 0.08039, RMP + 5 = 1.189 ± 0.07511, paired parametric t-test, two-tailed p-value = 0.0055. (I) (Left) Example trace showing change in the AHP (after-hyperpolarization). (Right) AHP in depolarized condition (red) compared to spontaneous condition (black). n = 7 axons from 5 mice, Average AHP (mV·ms), RMP = 236.8 ± 37.39, RMP + 5 = 162.2 ± 32.62, paired parametric t-test, two-tailed p-value = 0.0174

To isolate the effect of subthreshold membrane potential on AP waveform, we injected sustained current through the recording electrode to depolarize or hyperpolarize the axonal RMP (Fig. 5B, right–C). Sustained current injection shifted the axonal RMP approximately linearly across the tested range (Fig. 5C). To verify that our experiments were conducted in the axonal compartment, with minimal to no somatic influence, we measured AP firing frequency before and during current injections, since previous studies have shown that, in dopaminergic neurons, current injection into a purely axonal compartment does not modulate AP firing frequency(23). Indeed, upon current injection, we did not see a change in the frequency of spontaneously generated APs (Fig. 5D), confirming that our recordings were made sufficiently far from the soma and axon initial segment to prevent membrane currents in those compartments from influencing our axonal measurements.

Small, sustained depolarizations of the axonal RMP altered multiple features of the propagating AP waveform (Fig. 5E). APs measured without any current injections are labeled as RMP, whereas APs measured when RMP is depolarized by approximately 5 mV are labeled as RMP + 5. Upon depolarization of the RMP of dopaminergic axons in the MFB, we observed reduced peak voltages reached by the APs (Fig. 5F; n = 7 axons from 5 mice, Average peak (mV), RMP = 14.65 ± 3.949, RMP + 5 = 6.945 ± 4.169, paired parametric t-test, two-tailed p-value = 0.0004) and a decrease in the maximal rate of rise during the AP upstroke (Fig. 5G; n = 7 axons from 5 mice, Average depolarization slope (V/s), RMP = 261.5 ± 33.85, RMP + 5 = 193.9 ± 30.92, paired parametric t-test, two-tailed p-value < 0.0001), consistent with reduced availability of voltage-gated Na+ channels. Depolarization also increased the average AP duration at 50% depolarization (APD50) by 13.56 ± 3.5810 % (Fig. 5H; n = 7 axons from 5 mice, APD50 (ms), RMP = 1.047 ± 0.08039, RMP + 5 = 1.189 ± 0.07511, paired parametric t-test, two-tailed p-value = 0.0055) and reduced the integrated area of the AP-mediated afterhyperpolarization (Fig. 5I; n = 7 axons from 5 mice, Average AHP (mV·ms), RMP = 236.8 ± 37.39, RMP + 5 = 162.2 ± 32.62, paired parametric t-test, two-tailed p-value = 0.0174). Thus, modest shifts in axonal RMP, comparable to those produced by inhibition of tonic CIN–nAChR signaling, are sufficient to reshape propagating APs in dopaminergic axons.

These findings establish the RMP as an important determinant of the AP waveform that can be regulated by transmission from striatal CINs.

### Tonic CIN–nAChR signaling delays AP-evoked Ca^2^+ transients in striatal dopaminergic terminals

A predicted outcome from a small depolarization of the axonal RMP is faster AP conduction. In the cerebellum, for example, GABA-A receptor activation, which is depolarizing, increases AP conduction velocity(56). Here we find that nAChR antagonism also depolarizes dopaminergic axons, leading us to predict that this should also speed AP conduction. We therefore next asked whether this regulation influences AP conduction throughout the axonal arbor of dopaminergic neurons.

To measure the timing of AP onset in terminal dopaminergic axons, we expressed the genetically encoded Ca^2^+ indicator jGCaMP8s in the SNc dopaminergic neurons of DAT-Cre mice (Fig. 6A). APs propagating through dopaminergic axons were initiated by electrically stimulating the MFB outside the striatum. At the same time, AP-evoked Ca^2^+ transients were recorded from their terminals in the DMS at an average of 1386.7 ± 82.2 μm away (Fig. 6B–C). This configuration enabled direct activation of dopaminergic axons without the phasic stimulation of striatal CINs, as done in Figure 1 for DA release measurements. The advantage of using jGCaMP8s here is the faster onset and rise kinetics of jGCaMP8s over dLight(28, 57). Inhibition of nAChRs with DHβE did not alter the peak amplitude of the evoked Ca^2^+ transient (Fig. 6D–E; n = 11 recordings from 3 mice, Average ΔF/F0, Control = 0.01422 ± 0.0026, DHβE = 0.01397 ± 0.0026, paired parametric t-test, two-tailed p-value = 0.8270), consistent with no CIN stimulation, and with the results from Figure 1.

**Figure 6.**
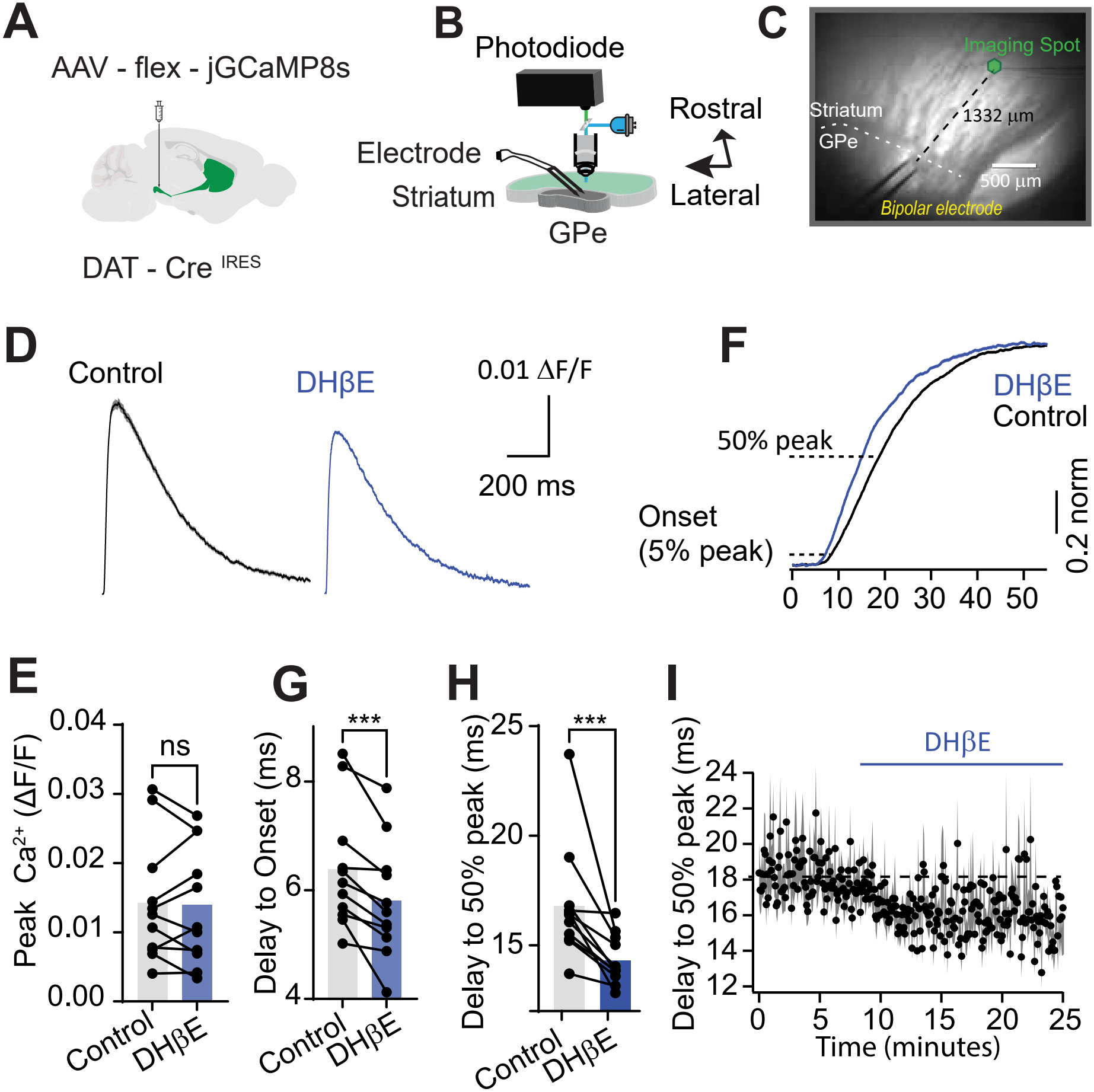
Tonic CIN–nAChR signaling delays AP-evoked Ca2+ transients in striatal dopaminergic terminals. (A) Cre-dependent jGCaMP8s injected into the SNc of DAT-Cre mice. (B) Schematic showing the experimental setup : Stimulation of propagating APs from the GPe while recording using LED excitation and photodiode in the DMS. (C) Brightfield image of horizontal DMS sections showing the imaging spot(green circle) for the representative traces. (D) Example photodiode traces showing propagating jGCaMP8s response to evoked AP by single electrical stimulation of bipolar electrode. Each trace shows an average trace of 100 sweeps along with ±SEM in control and DHβE (1μM) wash-in condition. (E) Normalized peak amplitude in DHβE (1μM) compared to control. n = 11 recordings from 3 mice, Average ΔF/F0, Control = 0.01422 ± 0.0026, DHβE = 0.01397 ± 0.0026, paired parametric t-test, two-tailed p-value = 0.8270 (F) Example photodiode trace zoomed in to show the onset of AP - evoked peak Ca. The onset is defined as the time when the trace has reached 5% of the peak. Each trace shows an average trace of 100 sweeps along with ±SEM in control and DHβE (1μM) wash-in condition. (G) The delay to onset (time taken to reach 5% peak) in DHβE (1μM) compared to control. n = 11 recordings from 3 mice, Average delay to onset (ms), Control = 6.386 ± 0.3384, DHβE = 5.808 ± 0.3207, paired parametric t-test, two-tailed p-value = 0.0013 (H) Example time course trace showing a reduction in the delay to 50% peak on DHβE (1μM) wash-in. (I) The delay to 50% peak in DHβE (1μM) compared to control. Average delay to 50% peak (ms), Control = 16.80 ± 0.7959, DHβE = 14.33 ± 0.3414, Wilcoxon matched-pairs signed rank test, two-tailed p-value = 0.0010.

Next, we quantified the latency between the stimulation pulse and the onset of the Ca^2^+ transient, defined as the time at which the signal reached 5% of its peak amplitude. We also measured the latency to 50% of the peak Ca^2^+ response to determine whether earlier signal onset was accompanied by an accelerated rising phase (Fig. 6F). DHβE shortened both the latency to Ca^2^+-signal onset and the latency to 50% of the peak response (Fig. 6G–I; n = 11 recordings from 3 mice, Average delay to onset (ms), Control = 6.386 ± 0.3384, DHβE = 5.808 ± 0.3207, paired parametric t-test, two-tailed p-value = 0.0013; Average delay to 50% peak (ms), Control = 16.80 ± 0.7959, DHβE = 14.33 ± 0.3414, Wilcoxon matched-pairs signed rank test, two-tailed p-value = 0.0010), indicating that the AP-evoked Ca^2^+ transient began earlier and rose to half-peak more rapidly following inhibition of tonic CIN–nAChR signaling. This reduction in half-peak latency developed over a time course similar to the DHβE-induced depolarization of the dopaminergic axon RMP (Fig. 6H).

Together, these findings show that tonic CIN–nAChR signaling hyperpolarizes dopaminergic axons. This mechanism controls AP propagation latency by an average of 9 ± 2.03% and is also sufficient to tune the AP waveform in the distal axon. Thus, tonic presynaptic cholinergic signaling regulates the timing of activity-evoked Ca^2^+ signals in dopaminergic terminals and the amplitude of unstimulated DA release.

## DISCUSSION

Cholinergic transmission onto dopaminergic axons has been mostly studied in the context of phasic activity changes, leaving a gap in our understanding of how tonic CIN activity modulates DA dynamics. In the present study, we identify tonic CIN activity as a novel mechanism controlling the RMP of striatal dopaminergic axons. Voltage recordings from dopaminergic axons demonstrate that tonic cholinergic signaling through β2-containing nAChRs maintains a hyperpolarized RMP across functionally distinct striatal regions. We further show that Na+/K+-ATPase pumps and SK channels also help maintain a hyperpolarized RMP, even without AP firing in the axon. Functionally, we show that modest shifts in axonal RMP are sufficient to reshape multiple characteristics of the propagating AP waveform. Finally, we show that tonic cholinergic signaling slows AP conduction through striatal dopaminergic axons, as reflected by earlier AP-evoked Ca^2^+ transients at dopaminergic terminals following nAChR inhibition. Together, these findings provide new insight into the role of cholinergic signaling in regulating dopaminergic neurons through their tonic firing patterns.

### Tonic nAChR activation hyperpolarizes the RMP of dopaminergic axons

Our results show that CINs, surprisingly, contribute to maintaining a hyperpolarized RMP in dopaminergic axons in the DMS and in the NAc core. Here, we consider three ways this effect could arise. First, nAChRs could directly modulate the RMP voltage through an ionic current. However, the results in Figure 1 contradict this possibility, since nAChR-mediated ionic currents are depolarizing at the resting voltages of dopaminergic axons(48, 49), and we report net hyperpolarization by these receptors under baseline conditions. Second, Na+ and Ca^2^+ ions entering the axon through nAChRs could act intracellularly to activate hyperpolarizing channels or pumps. Although the axonal nAChR current is small(10), the cytoplasmic volume of these structures is also small(58), making this mechanism plausible(44, 46). Consistent with this possibility, we found that blocking the Na+/K+-ATPase produces a large depolarization of the axonal RMP, while blocking Ca^2^+-activated SK channels produces a small but significant one. This asymmetry could reflect the positioning of these channels relative to the nAChRs, the relative amounts of Na+ and Ca^2^+ passing through nAChRs on dopaminergic axons, or the relative expression of the ATPase over SK in the axon.

Both mechanisms have established roles in the somatic physiology of dopaminergic neurons. The hyperpolarization between NMDA-induced AP bursts at the soma results from ouabain-sensitive electrogenic Na+ extrusion(47), and apamin-sensitive SK channels shape the same burst firing by opposing NMDA-induced depolarization(59). We now report that both contribute to setting the resting potential of dopaminergic axons. Importantly, this occurs in the absence of AP firing, the canonical mechanism driving Na+ influx into axons to activate these pumps, suggesting another source of Na+, such as from nAChR-mediated flux, also engages the ATPase. Dopaminergic neurons also have Na+ leak currents at rest in the soma(60, 61), which could likely provide an additional source of Na+ into axons at rest.

Finally, nAChR activation could result in metabotropic signaling that modulates the axonal RMP. For example, the activation of α7-containing nAChRs has been shown to initiate intracellular G protein signaling cascades (62) that could, in principle, activate a hyperpolarizing conductance in dopaminergic axons such as the G protein-coupled inwardly rectifying K+ channel, GIRK. However, there is less evidence for this mechanism in β2-containing nAChRs, and GIRK currents have not yet been shown to be in these axons. However, we cannot entirely rule it out. In sum, the flux of ions through the nAChR remains the most likely mechanism to explain how activation of nAChRs produces a standing hyperpolarization of dopaminergic axons.

### Changes in axonal RMP affect AP shape

Conventionally, APs are all-or-none digital signals that faithfully convey somatic information to presynaptic boutons. However, a more dynamic and complex understanding has emerged where axonal APs are subject to analog modifications in amplitude and kinetics through modulation of the axonal resting voltage(53, 54, 63). Large depolarizations in the range of 10-50 mV can significantly alter the shape and kinetics of dopaminergic APs in the axon(23, 55), but it was not clear whether voltage modulations on the order of a few mV could also produce meaningful changes in the AP. Here we show that RMP fluctuations between -5 and +5 mV around rest lead to meaningful changes in the amplitude and kinetics of somatically initiated APs. These include a reduction in peak amplitude, a decreased depolarization slope, an increased half-peak width, and a decreased AHP area. Each of these changes alone would likely alter stimulated DA release, yet their combined effect is difficult to predict. Decreased AP peak may activate fewer Ca^2^+ channels, while a longer half-peak width could increase total Ca^2^+ entry, two effects that may be offsetting.

Neither optogenetic stimulation of dopaminergic axons nor electrical stimulation of their fiber tracts in the GPe, two approaches that evoke release without recruiting phasic CIN activity, revealed an effect of tonic nAChR inhibition on the peak of evoked DA release. Either the changes in AP shape counteract one another, or peak release is too coarse a readout to resolve their effects. This finding agrees with in vivo work in which striatal nAChR blockade did not alter the amplitude of release evoked from the midbrain(12). However, in that study, the same manipulation enhanced the background DA tone, suggesting that tonic nAChR signaling affects this mode of DA release.

### Unstimulated DA release is decreased by tonic nAChR signaling

Phasic DA release in the striatum can be initiated through the activation of nAChRs on dopaminergic axons by axo-axonal cholinergic transmission(6, 8, 10). This phasic cholinergic signaling between axons is necessary for effortful behavior in mice, where acetylcholine released from accumbal interneurons acts on nAChRs on dopaminergic axon terminals to augment DA release specifically in high-effort contexts(11), and likely represents coordinated activation and bursting by multiple CINs, since flashes evoking single APs in a small population of CINs are sufficient to trigger DA release(8), though single CINs can also evoke large-amplitude DA release when bursting(64). However, CINs can also drive non-excitatory outcomes through nAChR activation, reducing unstimulated DA release as well as phasic DA release when stimulations are delivered less than 200 ms apart(12). Here we found that in an acute slice preparation, unstimulated DA release is potentiated when nAChRs are inhibited.

Unstimulated DA release has been described in several preparations. In RIM knockout mice, DA release evoked by electrical stimulation or by nAChR activation is abolished, while unstimulated axonal release persists and remains sensitive to reserpine(33). In the midbrain, individual exocytotic events are detectable as spontaneous D2 receptor-mediated currents that persist in the absence of AP firing(34), and this somatodendritic release also does not require RIM(35). In cultured dopaminergic neurons, AP-independent vesicular release occurs at individual boutons(65). Together, these studies indicate that spontaneous release proceeds through a vesicular mechanism independent of APs and of the fast release machinery that supports evoked transients.

One possible explanation for how inhibition of nAChRs potentiates unstimulated DA release is through the depolarization of the dopaminergic axonal RMP caused by the loss of nAChR signaling. In dopaminergic neurons, spontaneous somatodendritic release requires extracellular Ca^2^+ entry rather than mobilization of intracellular stores, implicating the spontaneous opening of voltage-gated Ca2+ channels (VGCCs) as the trigger(34). The same dependence has been established at central inhibitory synapses(66-69). Because VGCC open probability is steeply voltage dependent in this range, even a few mV of depolarization would be expected to increase the rate of spontaneous fusion events. Our data therefore suggest that unstimulated DA release depends on the voltage at which dopaminergic axons rest, which is regulated by tonic CIN firing. This striatal circuit mechanism for regulating dopaminergic RMP may be important for maximizing the signal-to-noise ratio of phasically stimulated DA transients.

### Tonic nAChR signaling controls AP propagation in dopaminergic axons

Instead of observing a significant effect of tonic nAChR signaling on peak DA release, we report here that tonic nAChR activity decreases AP conduction velocity, likely through modulation of the axonal membrane voltage. This result could alternatively be explained by a reduced time to threshold during stimulation, or by recruitment of axonal fibers farther from the stimulating electrode because of the depolarized RMP. However, we stimulated dopaminergic axon fibers outside of the striatum, and our voltage recordings from these axons showed no depolarization upon nAChR inhibition. What’s more, while recording properties of propagating APs in dopaminergic axons, we found that a depolarization of roughly the same amplitude as that elicited by nAChR inhibition reduces AP peak and upstroke dV/dt, which is evidence of reduced Na+ channel availability, making it unlikely that the depolarization lowers the stimulus threshold at the electrode. This evidence supports a depolarized RMP modulating AP conduction rather than spike initiation.

Notably, conduction velocity and AP amplitude are regulated by different components of the axonal voltage. Conduction velocity depends on how rapidly the membrane charges from rest to threshold, which is faster when the membrane is closer to threshold(70). AP peak and upstroke instead depend on the Na+ channels available once threshold is crossed, which is reduced by Na+ channel inactivation. A small depolarization could therefore speed conduction while reducing spike amplitude. This is supported by experimental evidence. In parallel fibers of the cerebellum, GABA-A-mediated depolarization speeds AP conduction(56). Furthermore, nAChR activation of myelinated thalamocortical axons shortens the latency of evoked AP discharges and enhances their probability and synchrony(71). CIN-dependent modulation of AP propagation in dopaminergic axons therefore represents a mechanism by which striatal neurons can modulate AP propagation through dopaminergic axonal arbors and the resulting timing, and potentially the synchrony, of DA release throughout the striatum. Because DA transmission is spatially discrete at the subcellular scale, with sparse activation of individual release sites producing localized D2 receptor-mediated responses across dendrites(72), the relative timing of AP arrival across the arbor may be a meaningful variable for postsynaptic decoding.

Here we describe subthreshold cholinergic control of DA signaling by striatal CINs. Tonic CIN activity keeps dopaminergic axons at a hyperpolarized RMP, suppressing unstimulated DA release and slowing AP conduction. Cholinergic transmission therefore not only triggers DA release, but also modulates the resting state from which dopaminergic axons operate.

## METHOD

### Mice

All animal husbandry and experimental procedures were approved by the Institutional Animal Care and Use Committee (IACUC) for the University of Michigan. The mice were group-housed on a 12 h light/12 h dark cycle (lights on 9 AM–9 PM) and at a constant temperature (22 ± 2°C), with ad libitum food and water access, in standard transparent filter-top caging. For all experiments, we used mice of both sexes. DAT-CRE (homozygous for Slc6a3tm1(cre)Xz; RRID: IMSR_JAX:020080) was crossed with Ai9 (homozygous for B6. Cg-Gt (ROSA)26Sortm9(CAG-tdTomato)Hze; RRID: IMSR_JAX:007909) mice. All litters of the cross were DAT-CRE: Ai9. For all electrophysiology experiments, we used DAT-CRE:Ai9 mice. For viral injections, DAT-CRE (heterozygous for Slc6a3tm1(cre)Xz) mice underwent stereotaxic injections at postnatal 39 or older and were used in experiments after at least 2 weeks.

### Viral Injections

All stereotaxic injections were performed using a Nanoject III (Drummond, USA) on a mouse stereotax (Kopf, USA). During injections, the mice were maintained under anesthesia (1–2% isoflurane). The viruses used for this study were AAV–Syn–FLEX–jGCaMP8s–WPRE, AAV–Syn–dLight1.2, AAV–Syn–dLight1.3b, and AAV–Syn–FLEX–ChrimsonR–tdTomato. In different experiments, jGCaMP8s and Chrimson-R were injected bilaterally into the SNc (AP: −3.2, ML: ±1.3, DV: −4.5) while dLight1.2 and dLight1.3b were injected into the dorsomedial striatum (AP: + 0.49, ML: ±1.4, DV: - 3.6). After each 300 nL lateral injection, the needle was kept in place for 10 minutes. After that, the needle was raised slightly and kept in that position for 5 minutes. Finally, the needle was raised at a rate of 0.1-0.2 mm per minute for 10 minutes before being removed. Following injections, mice were allowed to recover from anesthesia before being returned to their home cages, where they were kept under observation for 10 days and provided beneficial enrichment (scratching block). All experiments were carried out at least 2 weeks post-injection.

### Tissue Sectioning

For all experiments, mice were anesthetized using isoflurane, decapitated, and brains were rapidly extracted. Horizontal sections were cut at 330µm thickness on a vibratome (Campden Instruments, UK) while immersed in warmed (34ºC), slightly modified slicing aCSF containing (in mM): 198 glycerol, 2.5 KCl, 1.2 NaH2PO4, 25 NaHCO3, 20 HEPES, 10 glucose, 10 MgCl2, and 0.5 CaCl2. Sectioned tissues were immediately removed from the slicing aCSF and moved to a heated water bath (34ºC) containing a holding chamber containing warmed, modified holding aCSF containing (in mM): 92 NaCl, 2.5 KCl, 1.2 NaH2PO4, 30 NaHCO3, 20 HEPES, 35 glucose, 2 MgCl2, 2 CaCl2, 5 sodium ascorbate, 3 sodium pyruvate, and 2 thiourea. Throughout the process, 95% O2 and 5% CO2 were used to saturate the slicing aCSF and the holding aCSF. The sections were kept in the holding chamber in the heated water bath (34ºC) for 30 minutes, then allowed to reach room temperature before use for experiments for up to 8 hours. During experiments, slices were transferred to a heated (33ºC-35ºC) recording chamber that was continuously perfused with aCSF containing (in mM): 125 NaCl, 25 NaHCO3, 1.25 NaH2PO4, 3.5 KCl, 10 glucose, 1 MgCl2, and 2 CaCl2, saturated with 95% O2 and 5% CO2.

### Electrophysiology

Ex vivo electrophysiology experiments were performed in brain sections from DAT-CRE:Ai9 mice aged at least 6 weeks.

Whole–cell recordings of axons in the medial forebrain bundle were made using borosilicate pipettes (4 – 6 MΩ) filled with internal solution containing (in mM): 135 KMeSO4, 10 NaCl, 10 HEPES, 2 MgCl2, 0.1 CaCl2, 0.5 EGTA, 14 phosphocreatine, 4 Mg–ATP, and 0.3 GTP adjusted to a pH of 7.35 with KOH, 275 – 285mOsm. For whole–cell recordings, sections kept at room temperature were moved to a heated (33–35ºC) recording chamber, which was continuously perfused with aCSF for at least 15 minutes.

Perforated patch-clamp recordings of axons in the dorsomedial striatum, nucleus accumbens, and the medial forebrain bundle were done using borosilicate pipettes (5 – 7 MΩ) filled with an internal solution containing (in mM): 135 KCl, 10 NaCl, 2 MgCl2, 10 HEPES, 0.5 EGTA, 0.1 CaCl2, adjusted to a pH value of 7.43 with KOH, 278 - 285mOsm. The pipettes were first backfilled with ∼1 µL of “clean” internal solution lacking gramicidin, followed by internal solution containing 10 µg/mL (perforated – patch on the main axon) or 100 µg/mL (perforated – patch of axons in the striatum and nucleus accumbens) of gramicidin. For perforated–patch recordings in the main axon, sections kept at room temperature were moved to a heated (33–35ºC) recording chamber and continuously perfused with aCSF for at least 15 minutes. For perforated–patch recordings of axons in the striatum and the nucleus accumbens, the slices were continuously perfused with slightly modified iso. aCSF containing CGP (300 nM), sulpiride (300 nM), and scopolamine (1 μM) or atropine (100 nM) to block GABA-B, dopamine D2, and muscarinic receptors for isolating nAChR signaling.

### Fluorescence imaging

Ex vivo fluorescence imaging was carried out in DAT-CRE (heterozygous for Slc6a3tm1(cre)Xz) mice injected with jGCAMP8s, dLight1.3b and/or Chrimson-R and in wildtype mice injected with dLight1.2. For these imaging experiments, a white-light LED was used with a GFP filter set to identify dopaminergic axons in the DMS expressing the virus. Both Ca2+ signals and dopamine transients were visualized using a photodiode (2151 Femtowatt Silicon Photoreceiver, USA) mounted on the top port of an upright microscope (Scientifica, UK). Signals were acquired every 5 seconds (jGCAMP8s) or every 120 seconds (dLight1.2) with a Digidata 1500B (Axon Instruments, USA), or with a dPatch (Sutter, USA), and sampled at 10 kHz. Ca2+ signals and dopamine transients were stimulated by tungsten bipolar electrodes (250 µm tip separation, MicroProbes, USA) placed in the GPe away from the imaging site in the dorsomedial striatum. Single stimulations of 300 µs were delivered using an IsoFlex Stimulus Isolator (MicroProbes) with amplitudes ranging from 300 µA to 3 mA. To set the stimulation intensity, we acquired a signal near a stimulating electrode, then reduced the intensity to about 75% of the maximum response. We acquired distal recordings by iteratively moving the imaging spot farther from the stimulation spot until the signal was no longer resolvable, then returned to the previous spot. During experiments, all imaging was done in iso. aCSF.

### Quantification and Statistics

All analyses were done in IgorPro9 (Wavemetrics, USA), while statistical tests were done in Prism 10 (GraphPad, USA) and IgorPro9. Datasets were first tested for normality using the Shapiro–Wilk test and then compared using a parametric two-tailed t-test or a Wilcoxon signed rank test (for non-parametric data). For unpaired datasets, we used a Student’s t-test for parametric data and a Mann-Whitney U test for non-parametric data. For comparing more than two groups, repeated measures one–way ANOVA followed by Tukey’s post hoc test for multiple comparisons between all groups. We reported the means for both parametric and non-parametric data. For column graphs, all individual datasets from each experiment were shown, and the mean of each condition was reported as mean ± standard error of the mean (s.e.m.). For time course graphs, the error bars were shown as the standard error of the mean (s.e.m).

## Acknowledgements

We thank members of the Kramer Lab for their input on the manuscript and experimental design.

## Funding

Startup funds given to PK; DA065668 awarded to PK

## Author Contributions

Conceptualization: PK and VG; Methodology: PK and VG; Software: PK and VG; Validation: PK and VG; Formal Analysis: PK and VG; Investigation: PK and VG; Resources: PK; Data Curation: PK and VG; Writing – Original Draft: VG; Writing – Review & Editing: PK and VG; Visualization: PK and VG; Supervision: PK; Project Administration: PK; Funding Acquisition: PK and VG

## Declaration of Interests

The authors have no competing financial interests to declare.

---

**Supplementary Fig 1.**
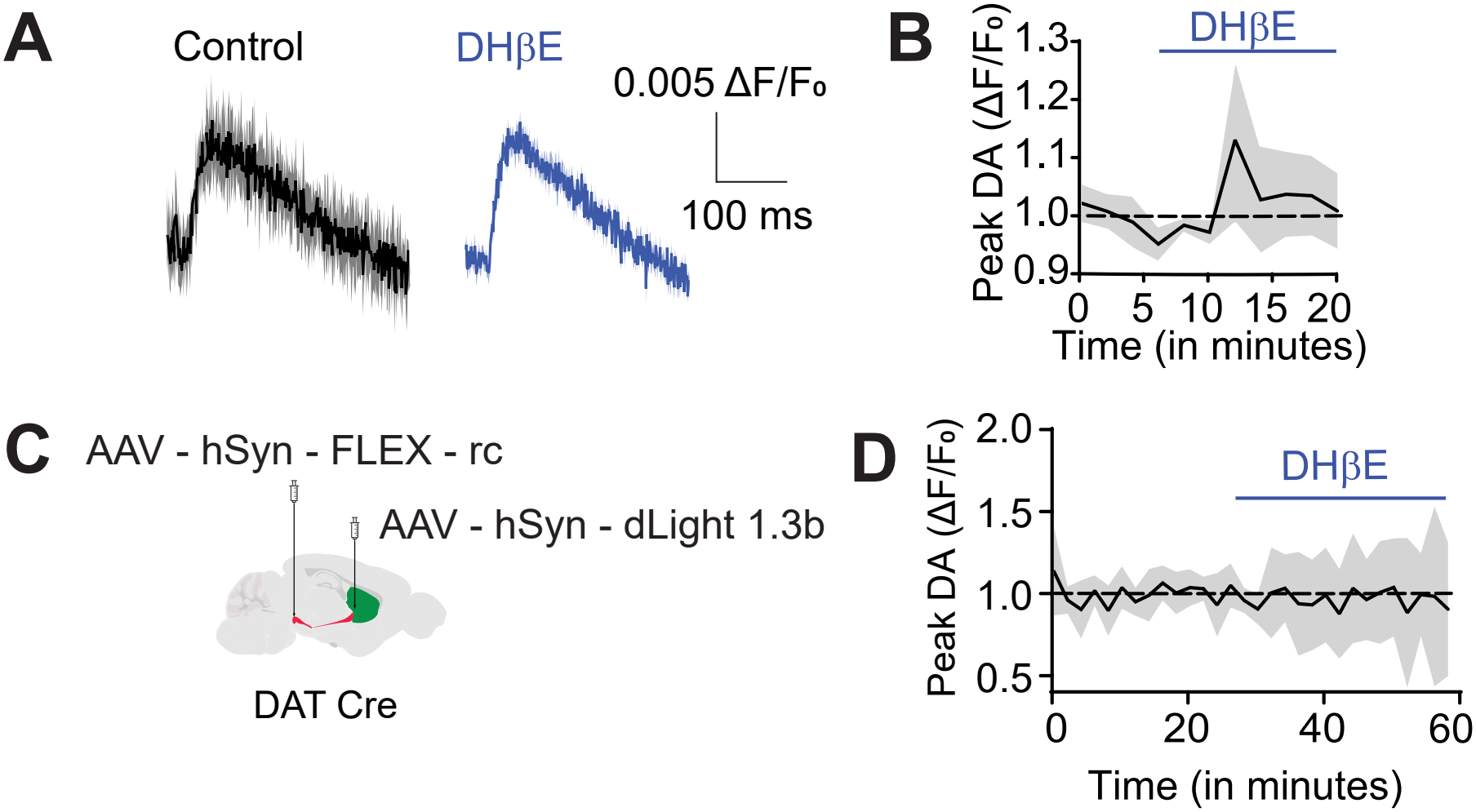
Expanded analysis of DA release. (A) Example photodiode traces showing propagating dLight1.2 response to evoked AP by single electrical stimulation of bipolar electrode. Each trace shows an average trace of 5 sweeps in control and 8 sweeps in DHβE (1μM) wash-in condition along with ±SEM. (B)Average time course trace showing no change in peak (normalized) dopamine released on DHβE (1μM) wash-in. 6 recordings from 3 mice. 1 of the recordings was done in iso.ACSF containing gabazine (10μM). (C) dLight1.3b injected into the DMS of DAT-Cre mouse while rc (ChrimsonR-tDTom) injected into the SNc. The experimental set-up : Optogenetic stimulation of DA axons causing depolarization while recording LED excitation and photodiode in the DMS. (D) Average time course trace showing no change in peak (normalized) dopamine released on DHβE (1μM) wash-in. 6 recordings from 3 animals.

## Notes

### Competing Interest Statement

The authors have declared no competing interest.

